# AMRsift: which antimicrobial resistance associations survive adjustment, and which adjustments were never made

**DOI:** 10.64898/2026.12.19.775439

**Authors:** Ankit Thakur, Mahesh Kulharia

**Affiliations:** Centre for Computational Biology and Bioinformatics, Central University of Himachal Pradesh, Dharamshala, Himachal Pradesh, India, 176202

**Keywords:** Antimicrobial resistance, bacterial genomics, sensitivity analysis, logistic regression, reproducibility, R

## Abstract

**Background:** An association between a genomic feature and antimicrobial susceptibility can lose statistical support after adjustment. A list of significant results cannot tell readers whether the estimate changed direction, became less precise, or could no longer be estimated, nor whether the covariates named in the methods actually entered the fitted model. AMRsift links each association to its model history so that these outcomes can be distinguished.

**Results:** The R package compares successive logistic models and records, for every test at every step, the covariates used, effect estimates, standard errors, adjusted P values and fit diagnostics. We examined results from 11 *Staphylococcus aureus* cohorts comprising 314 feature–drug tests. Of 170 tests significant at baseline, 63 (37.1%) remained significant in the same direction, 104 (61.2%) had an estimable but nonsignificant final result and three (1.8%) lacked a usable final estimate; a further 23 tests met the final threshold without meeting the baseline threshold, so the ratio of endpoint totals (50.6%) overstated persistence by 13.5 percentage points. Every estimate carries a record of the model that produced it, including whether each requested adjustment domain contributed a column to the fitted model. Auditing a single organism-agnostic set of determinant patterns against six organisms showed two ways such a set fails: it matched no staphylococcal determinant at all, and elsewhere it counted chromosomal determinants as acquired, 16 of 21 matches in *Acinetobacter baumannii* and 16 of 19 in *Pseudomonas aeruginosa*. AMRsift therefore takes the determinant groups as an argument, with a curated catalogue of 69 patterns in 24 classes, organism presets, and a check that reports what each group would count before any model is fitted. On a synthetic cohort in which the association is generated entirely by lineage, modelling lineage removes the association (q = 1.00), whereas omitting the lineage term leaves it intact (q = 3.6 × 10e-9).

**Conclusions:** AMRsift lets investigators trace changes in statistical support to individual model records and check which adjustments were actually applied. The worked example illustrates why the number of significant results at the final step cannot by itself measure persistence of baseline findings, and the determinant audit shows why an adjustment set should be verified against the organism’s own determinants before it is reported.

## Background

An investigator who finds 170 significant associations before adjustment and 86 afterwards might conclude that about half survived. That calculation assumes every association in the second list also appeared in the first. It also treats a failed estimate in the same way as a precise estimate near zero. Both assumptions can be checked if the analysis preserves a record for every test at every step.

Bacterial surveillance makes these distinctions particularly important. Related isolates share parts of their genomes, and the distribution of lineages can vary across sampling locations and periods. A feature associated with susceptibility in a pooled collection may have little variation within a lineage. Population structure therefore affects both the interpretation of an association and the information available to estimate it [1].

Software for microbial association studies, including pyseer, provides models that account for population structure [2]. A complementary question arises when investigators have several plausible adjustment sets. Which findings persist across those choices, and what changed in the fits that disagree? General specification analysis tools such as specr allow researchers to define and compare alternative analyses [3]. Applying this approach across surveillance cohorts also requires decisions about test eligibility, missing estimates, multiplicity and the meaning of agreement.

A third question is rarely asked at all: whether the covariates named in a methods section were present in the model that produced the reported estimate. A covariate that is constant within a cohort is dropped before fitting, usually without comment. The adjustment is then reported but never made. We show below that this is not a hypothetical concern.

AMRsift brings these decisions together in a set of linked R tables. Each feature retains its identity as the adjustment set changes. A second record describes the model that produced each estimate. We evaluated this reporting approach on saved association results, concentrating on three questions. How much information is lost when only endpoint totals are reported? How can a reader tell whether a requested group of covariates contributed to the fitted model? And does the software give the right answer when the answer is known in advance?

## Implementation

### Inputs and units of analysis

AMRsift takes prepared susceptibility records, binary genomic feature matrices, lineage assignments, sampling metadata and genome-level mobile element counts. Assembly identifiers connect the tables. The package begins after sequence processing and feature annotation. A cohort comprises records for one organism and one antimicrobial. A test pairs one eligible feature with the cohort outcome. An assembly can contribute to several drug cohorts, so a total across cohorts counts tests and cannot be interpreted as a count of independent isolates.

### Model sequence and diagnostic records

The baseline model relates the binary outcome to one feature. Successive models request adjustment for lineage, selected groups of co-occurring resistance features, sampling characteristics and mobile element burden. The sampling terms describe geography, collection period, source and host. The burden terms summarize counts across the genome; they cannot establish that a particular feature is located on a mobile element.

The default implementation uses logistic regression with a random intercept for lineage when three or more pooled levels are available, implemented in lme4 [4], and a fixed effect when exactly two remain, so that every lineage-adjusted model contains a lineage term. A single level provides no lineage contrast. The feature under study is excluded from its own group count.

For each step, the sequence table stores the log odds ratio, standard error, P value, adjusted P value and estimate status. The companion diagnostic table records the estimator, the lineage representation, the active domains, dropped terms, convergence, singularity and warnings. Constant terms disappear before fitting, so a domain can be requested without contributing a column to the fitted model. A dedicated field reports the state of the mechanism domain as fitted, constant, no matching features, dropped, or not requested, so that an empty adjustment cannot be mistaken for a fitted one of little influence. The status of a coefficient and the status of the random effects are recorded separately.

### Determinant groups for the co-carriage layer

Which determinants count as co-carried mechanisms is a biological decision that depends on the organism and the drug, so it is an argument rather than a constant. Groups can be taken from an organism preset, assembled from classes of a curated catalogue of 69 patterns in 24 classes, or supplied as named sets of patterns. The catalogue separates acquired determinants from the chromosomal determinants that nearly every isolate of a species carries, because a near-constant column adds no adjustment and because the index feature would otherwise be subtracted from a count it does not belong to. Each group enters the model as one count covariate.

A helper reports which of a cohort’s features each group would count, before any model is fitted. We recommend running it as a matter of routine: it is the only way to distinguish a group that contributes nothing from a group whose contribution is small. The catalogue reflects widely used classifications, but allele reports change and no list covers every allele, so it is a documented starting point rather than an authority.

A single pattern set applied to every organism is the obvious simplification, and it fails in both directions. Patterns written for one group of organisms match nothing in another; and within the organisms they were written for, a bare substring match cannot separate an acquired determinant from the chromosomal enzyme of the same family. The Results quantify both failures across six organisms. A fixed set can still be supplied explicitly, which is what reproducing a published analysis requires.

### Tracking the same tests across models

The default applies the Benjamini–Hochberg procedure [5] within each cohort at each step, with the family size held at the number of tests estimable before adjustment. Holding the family fixed prevents the threshold from loosening as adjustment removes tests from the model, which would otherwise make later steps more permissive exactly where attenuation is being measured. Two alternative families, the P values obtained at each step and every attempted test, are selectable. We use q for the resulting adjusted P value and define significance as q < 0.05. This adjustment is local to the cohort and step; it does not provide a single error guarantee across every model and cohort.

Let B and F denote the sets of significant tests at baseline and at the final step. The package field retained identifies their intersection. The separate sign_reversal flag distinguishes tests whose coefficients changed sign within that intersection. We report same-direction retention as the number in the intersection with concordant signs divided by the size of B. We partition the remaining baseline results into reversals, estimable nonsignificant results and unavailable estimates. Tests in F outside B are reported separately.

The distinction matters even when the two endpoint lists have the same length. If a test leaves the list and another enters it, the total is unchanged. Matching by cohort and feature exposes both changes. The same matching rule links a missing estimate to the recorded reason for its absence.

### Sensitivity analyses and interface

The cumulative sequence gives one ordering of the adjustment domains. To summarize sensitivity to ordering, AMRsift evaluates all 16 subsets of four domains. For a subset S, let m(S) be the absolute value of the feature coefficient. For each domain, the software averages the decrease in m when that domain is added over the 24 orderings, using the equivalent Shapley subset weights [6]. The four contributions sum to the baseline magnitude minus the final magnitude. A negative contribution indicates an increase on average. Attribution is withheld if any required magnitude is unavailable.

Alternative specifications include Firth penalization with fixed lineage effects [7], country in place of region and linear year in place of collection period; comparisons use the baseline-selected feature family. The first comparison changes both the estimator and the representation of lineage. Region and period refits describe recurrence within the same registry. A separate permutation option relies on exchangeability within lineage and region blocks. We did not use permutation results to support biological inference in this evaluation.

The R interface supports single cohorts and batches. A local Shiny interface opens the bundled example or prepared data, selects the determinant groups and the multiplicity family, reports the feature matching before fitting, and reviews and downloads results. The interface and the programmatic workflow share the modelling code. A separate optional audit checks prepared input tables.

### Evaluation design

We examined 11 *Staphylococcus aureus* drug cohorts derived from the NCBI Pathogen Detection registry [8]. The source study grouped resistant and nonsusceptible calls together and used susceptible calls as the comparison group. Intermediate, susceptible-dose-dependent and uninterpreted records were excluded. We summarized existing output tables without refitting the models. The cohort sizes ranged from 374 to 1,210 records.

For the worked example we joined sequence and final diagnostic records by drug and feature, checked for duplicate or unmatched keys, and counted endpoint transitions.

Two further evaluations address questions a single worked example cannot answer. First, we audited one organism-agnostic determinant pattern set, “KPC|NDM|OXA|VIM|IMP” and “CTX|SHV|TEM”, against the distinct feature identifiers of all six organisms in the source programme, classifying every matched identifier against the catalogue as acquired, chromosomal or other. Second, we constructed a synthetic cohort of 240 isolates in two lineages in which the association between a marker feature and the phenotype is generated entirely by lineage, with sampling and burden covariates held constant, and asked whether the software removes an association whose confounding structure is known by construction.

## Results

### Endpoint totals overstate persistence

Of 314 tests, 170 met the baseline threshold and 86 met the final threshold. The ratio of those totals was 50.6%. Matching the two lists showed that 23 of the 86 final findings (26.7%) had been outside the baseline set. The intersection comprised 63 tests, all with concordant signs. Same-direction retention was therefore 63/170 (37.1%). Using the endpoint ratio would have overstated persistence by 13.5 percentage points (Fig. 1a; Table 1).

**Table 1.** Endpoint classification of the 314 feature–drug tests.

| **Baseline status** | **Final significant** | **Final nonsignificant<sup>1</sup>** | **Unavailable** | **Total** |
|---|---|---|---|---|
| Significant | 63 | 104 | 3 | 170 |
| Other<sup>2</sup> | 23 | 94 | 27 | 144 |
| **All tests** | **86** | **198** | **30** | **314** |

<sup>1</sup> Estimable with q ≥ 0.05. <sup>2</sup> All tests outside the baseline significant set, including any unavailable baseline estimates. Counts refer to tests. The 63 tests significant at both endpoints had concordant signs.

**Fig. 1.**
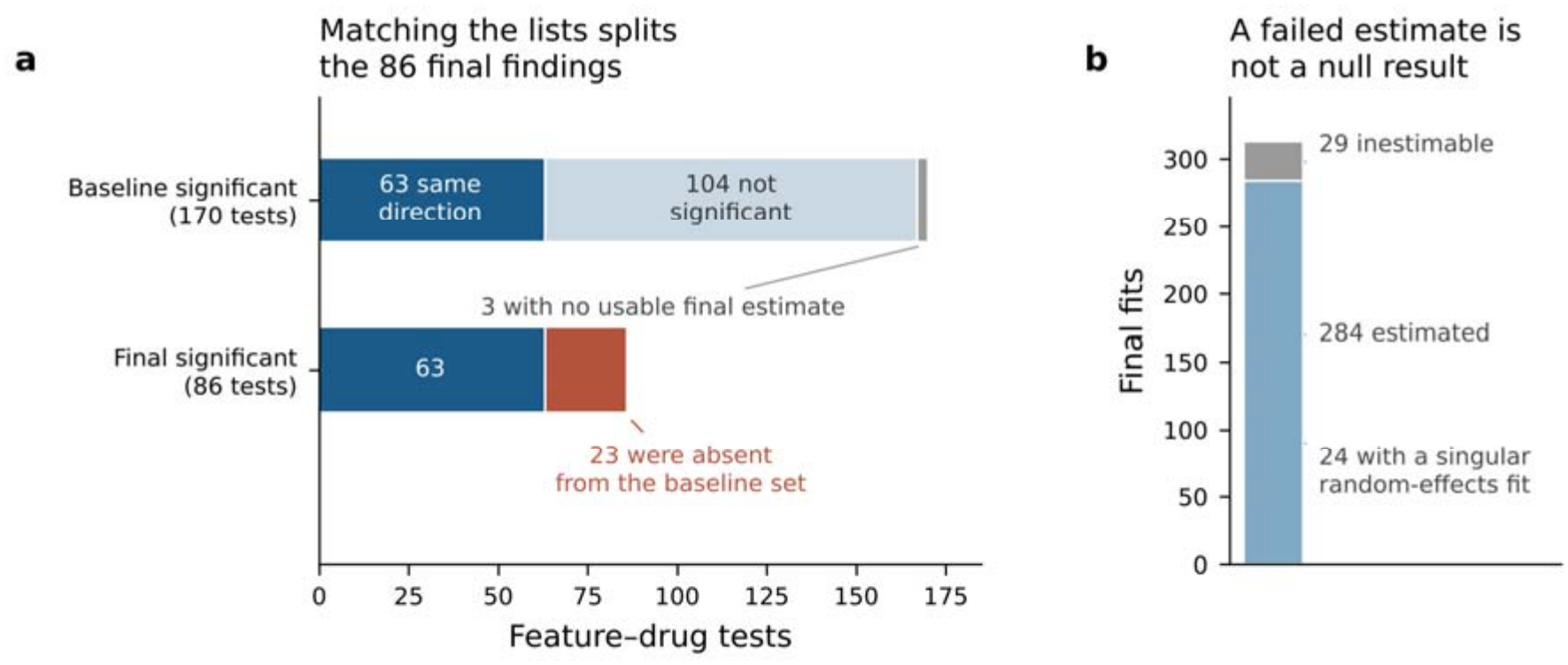
What happened to 170 baseline associations in the worked example. **a**, The baseline-significant set (170 tests) partitioned by final outcome, and the final-significant set (86 tests) partitioned by baseline status. Sixty-three tests are significant at both endpoints with concordant signs; 23 of the 86 final findings were absent at baseline, so the ratio of totals is not a persistence rate. **b**, Estimate status of all 314 final fits. Counts were summarised from saved sequence and diagnostic tables; no model was refitted.

### A failed estimate answers a different question

Among the 107 baseline findings that did not persist, 104 had a usable final estimate and three did not. Reporting 30 unavailable results against the denominator of 170 would assign 27 failures to the wrong group. Across all 314 tests, the software classified 29 final fits as inestimable and recorded one fitting error. The remaining 284 had estimates, including 24 with a singular random-effects fit; three of the 63 same-direction findings carried this warning (Fig. 1b).

These counts separate two decisions a reader might otherwise conflate. The package accepted the feature coefficient in a singular fit under its estimability criteria. The warning still identifies a model for which the random-effects structure warrants scrutiny. A significant coefficient alone does not convey this information.

### What changed at each step

Within the fixed set of 170 baseline findings, 137 met the threshold after lineage adjustment. The next step requested adjustment for co-occurring features and again yielded 137. The count fell to 126 after sampling adjustment and 63 after the final step. These are counts at each step, with eligibility fixed at baseline; they do not require a test to have remained significant at every intervening step.

### The records report which domains entered each model

A step whose count does not change admits several explanations. A fitted term could have had little influence, or changes in opposite directions could have cancelled in the total. A third possibility is more basic: the term may never have been in the model. A group of determinants that matches no feature in a cohort yields a constant column, which is dropped before fitting, so the domain is requested in the model formula and absent from the fit.

The records distinguish these cases without the reader having to infer them. Every fit carries an active-domain list and a state for the co-occurrence domain, which reads fitted, constant, no matching features, dropped or not requested. The package tests pin this behaviour: a group matching no feature is recorded as no matching features at every step that requests it and is absent from the active-domain list, while a group that matches is recorded as fitted and appears there. The same information is available before any model is fitted, from the matching check, which is where we recommend it be read.

### The determinant patterns were specific to one group of organisms

That possibility is not hypothetical. The organism-agnostic pattern set we audited describes determinants of Enterobacterales. None of the 32 distinct *S. aureus* features matched either pattern, so under that set both count covariates would be constant at zero and dropped before fitting in every model of this cohort, leaving a co-occurrence domain requested in each formula and present in none of the fits.

Auditing the same set against all six organisms showed a second failure mode, this time in the organisms the patterns were written for (Fig. 2; Table 2). The string OXA matches the chromosomal OXA-51-family oxacillinases intrinsic to *A. baumannii* and the chromosomal OXA of *P. aeruginosa*, and the strings SHV and TEM match narrow-spectrum and chromosomal enzymes. Of 21 matched determinants in *A. baumannii*, 16 were chromosomal and four were acquired carbapenemases; of 19 in *P. aeruginosa*, 16 were chromosomal and two acquired; of 32 in *K. pneumoniae*, 14 were chromosomal. A count dominated by a determinant that nearly every isolate carries is close to constant, and self-exclusion then subtracts an index feature from a count it does not belong in. Conversely, the organism presets count determinants the agnostic set never matched in all six organisms, from two in *K. pneumoniae* to 16 in *A. baumannii* and all 13 in *S. aureus*.

**Table 2.**
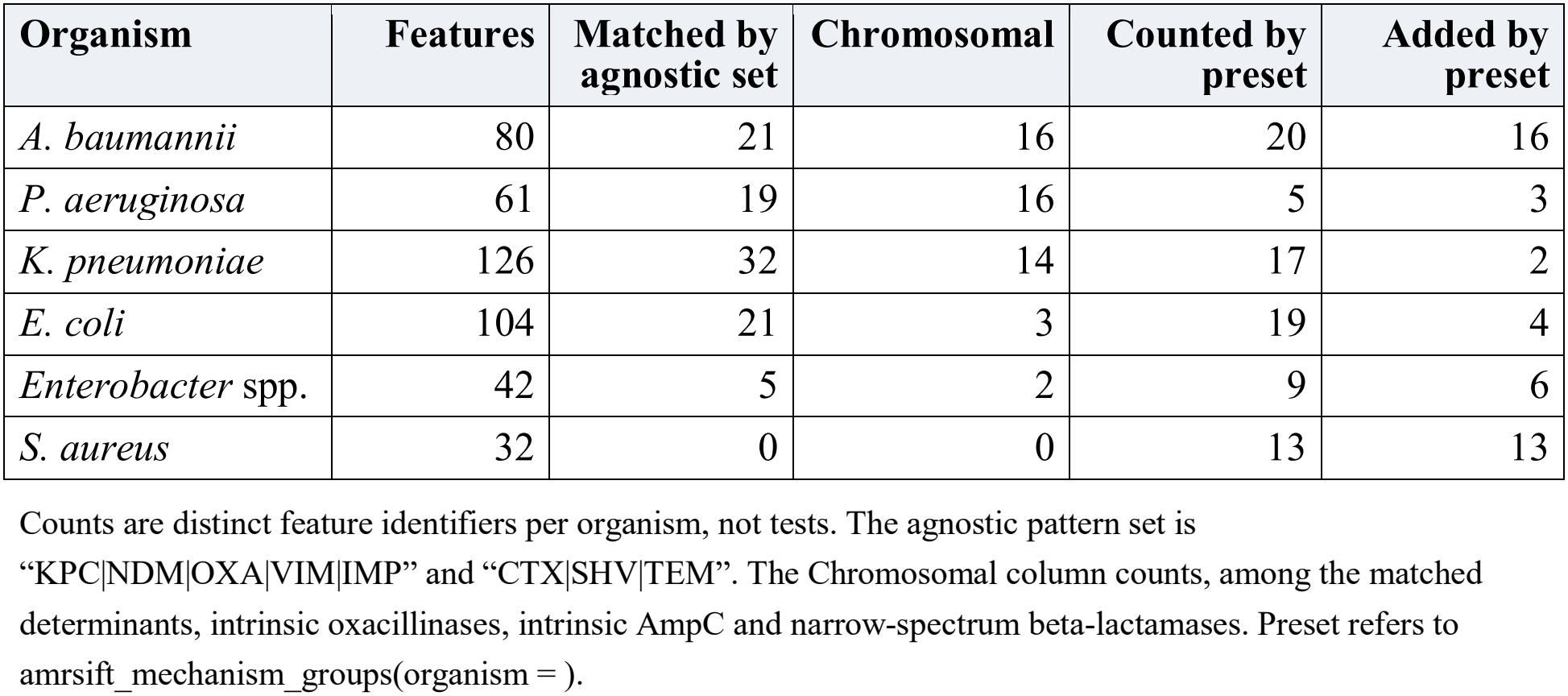
What one organism-agnostic determinant pattern set matched, by organism.

| **Organism** | **Features** | **Matched by agnostic set** | **Chromosomal** | **Counted by preset** | **Added by preset** |
|---|---|---|---|---|---|
| *A. baumannii* | 80 | 21 | 16 | 20 | 16 |
| *P. aeruginosa* | 61 | 19 | 16 | 5 | 3 |
| *K. pneumoniae* | 126 | 32 | 14 | 17 | 2 |
| *E. coli* | 104 | 21 | 3 | 19 | 4 |
| *Enterobacter* spp. | 42 | 5 | 2 | 9 | 6 |
| *S. aureus* | 32 | 0 | 0 | 13 | 13 |

Counts are distinct feature identifiers per organism, not tests. The agnostic pattern set is “KPC\|NDM\|OXA\|VIM\|IMP” and “CTX\|SHV\|TEM”. The Chromosomal column counts, among the matched determinants, intrinsic oxacillinases, intrinsic AmpC and narrow-spectrum beta-lactamases. Preset refers to amrsift\_mechanism\_groups(organism = ).

**Fig. 2.**
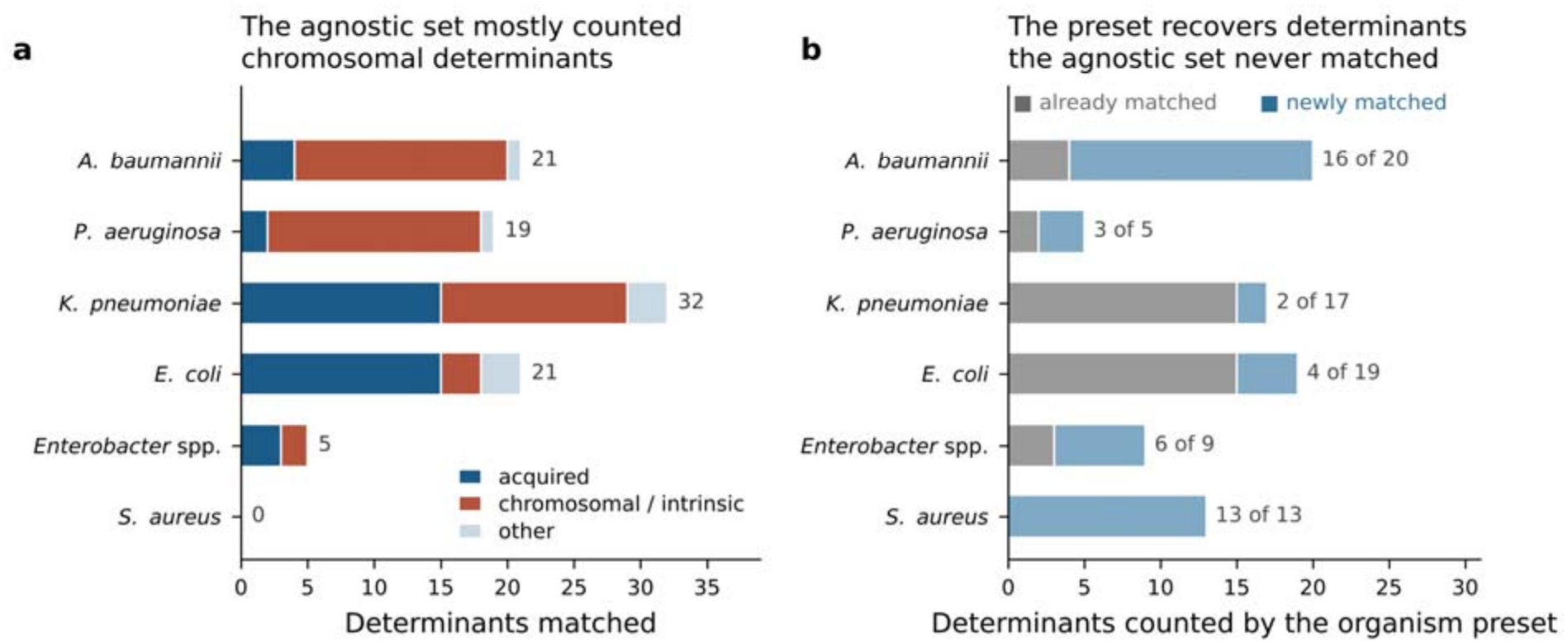
One organism-agnostic set of determinant patterns, audited against six organisms. **a**, Determinants matched by the patterns “KPC|NDM|OXA|VIM|IMP” and “CTX|SHV|TEM” in each organism, classified against the catalogue as acquired, chromosomal or other. The set matches nothing in *S. aureus*, and in the two non-fermenters most of what it matches is chromosomal. **b**, Determinants counted by the organism preset, split by whether the agnostic set matched the same identifier. Counts are distinct feature identifiers, not tests.

Neither failure is visible in a table of coefficients, and neither raises an error. Both are visible in one line of output from the matching check, run before any model is fitted. This is why the package treats the determinant groups as a declared argument rather than a default, and reports what they matched alongside the estimates they condition.

### A control with a known answer

Summarizing saved tables shows that the software reports consistently; it cannot show that the reported quantity is right. We therefore constructed a cohort of 240 isolates in two lineages in which the marker feature is associated with the phenotype only because both track lineage. Before adjustment the association is strong (log odds ratio +1.69, q = 3.6 × 10□□). With lineage in the model the adjusted estimate is zero to three decimal places and the association is removed (q = 1.00); the test is not retained.

The same cohort bounds a modelling decision. Two pooled lineage levels give a random intercept nothing to estimate, so the software fits lineage as a fixed effect there. Omitting the term instead, which is the alternative when a random intercept is unavailable, leaves the lineage-adjusted result identical to baseline (q = 3.6 × 10□□) and the spurious association is retained. Ten of 142 cohorts in the source programme had exactly two pooled levels, so the choice is not rare. The control runs as part of the package test suite.

### Testing

The package ships a test suite that runs under R CMD check, which completes with no errors, warnings or notes. The suite pins the behaviour this article relies on: the estimability thresholds; the multiplicity family, including that the default never uses a family smaller than the set of P values being adjusted; the Shapley efficiency identity; the five-outcome endpoint classification, with sign reversals separated from same-direction retention; the determinant matching, asserted against real feature identifiers from all six organisms; the recorded state of the co-occurrence domain for a group that matches and one that does not; and the synthetic control above. A second file exercises the graphical interface through the Shiny test server, including that a cohort can still be fitted when no preset exists for its organism.

These are regression tests, not external validation. They establish that a change to the software cannot silently alter the conventions reported here; they say nothing about whether the conventions are the right ones for a given study.

### Performance

On a 240-isolate cohort with 80 additional binary features, one core of R 4.5.3 completed the four-step sequence in 1.4 s and the sequence with Shapley attribution, specification stability and block refits in 1.6 s. Elapsed time rose approximately linearly with the number of eligible features (0.22, 0.35, 0.76 and 1.36 s for 10, 20, 40 and 80 added features). Permutation testing dominates the cost of a full run, since each draw refits the sequence; it is therefore optional and off by default.

## Discussion

### Relationship to other software

The choice of software depends on the question. For a genome-wide scan in a structured bacterial population, pyseer supports several representations of genomic variation and models of population structure [2]. AMRsift starts with an existing binary feature matrix and pooled lineage assignments. The latter are a coarser representation of relatedness than a genomic similarity matrix, and researchers who need fine-scale kinship adjustment should take this difference into account.

For a study comparing many investigator-defined analytic choices, specr offers a flexible specification framework [3]. AMRsift fixes a narrower set of comparisons and supplies cohort-specific output conventions. In the present example the practical benefit was the ability to reconcile the final findings with the baseline findings test by test, and to read from the records which covariates each estimate was conditioned on. This comparison concerns documented functionality; we did not measure comparative runtime, memory use, statistical power or accuracy.

### Interpretation and limitations

A change in significance can reflect a change in the coefficient, its standard error or the distribution of other P values in the same family. Logistic odds ratios are also noncollapsible, so a change after adjustment can arise even in the absence of confounding [9]. The Shapley calculation allocates a change in coefficient magnitude across model terms; it cannot determine how much confounding a biological process caused. Because absolute values discard direction, a large sign change can coexist with a small change in magnitude.

The worked example concerns one organism and a limited set of drug cohorts, which bounds what can be said about the four-domain sequence from it. The same feature may recur across cohorts, and isolates may contribute to several comparisons. The reported fractions describe these records; they are unsuitable as estimates of the proportion of causal determinants in a population. Variation in laboratory reporting and the selection of isolates for sequencing further limit generalization.

The determinant catalogue introduced here is a convenience, not a classification standard. Its assignments follow widely used groupings, but allele-level classification is revised as new reports appear, several families contain alleles of more than one functional class, and some assignments depend on the host species. The pre-fitting check exists because we do not expect the defaults to be correct for every cohort.

Several aspects of the evaluation remain open. A regression suite tests that the software keeps its own conventions, whereas external validation would require independent observations. The synthetic control establishes correct behaviour on one known confounding structure, not on the range of structures encountered in surveillance data. A direct comparison on common inputs would be needed to establish whether linked diagnostics reduce analysis time or reporting errors relative to other workflows.

## Conclusions

In this example, counting final findings gave an incomplete account of what happened to baseline associations. Matching tests across models exposed 23 final findings absent at baseline, distinguished three unavailable estimates from 104 nonsignificant results, and revealed an adjustment domain that was requested in every model and fitted in none. Tracing that domain to its cause showed a defect that would otherwise have been invisible, and that also affects the organisms the software was written for. AMRsift preserves the records needed to make these distinctions explicit in reports of association robustness, and we recommend that the covariates actually fitted, and not only those requested, be reported alongside the estimates they condition.

## Supporting information

AdditionalFile3_determinant_matching

## Availability and requirements

Project name. AMRsift 0.4.0.

Project home page. https://github.com/kulharia/AMRsift

Operating systems. Platform independent; developed and tested on Ubuntu Linux. Programming language. R ≥ 4.1.0.

Other requirements. lme4 and logistf. The optional graphical interface uses shiny; the optional input audit uses Python ≥ 3.10, pandas and jsonlite.

License.

Any restrictions to use by non-academics.

### Abbreviations

AMR: antimicrobial resistance
APC: article processing charge
ESBL: extended-spectrum beta-lactamase
NCBI: National Center for Biotechnology Information
SHA: Secure Hash Algorithm.

## Declarations

### Ethics approval and consent to participate

This analysis used existing public surveillance data and aggregate model outputs.

### Consent for publication

Not applicable.

### Availability of data and materials

Registry data originate from NCBI Pathogen Detection [8]. Additional file 1 gives the cohort counts. Additional file 2 reconstructs them from the saved sequence and diagnostic tables. Additional file 3 gives the per-organism determinant matching behind Table 2 and Fig. 2.

### Competing interests

The authors declare that they have no competing interests.

### Funding

The work was not funded by any agency.

### Authors’ contributions

MK developed the algorithm and AT and MK wrote the codes and prepared manuscript.

## Acknowledgements

The authors thank the Central University of Himachal Pradesh for laboratory and computing facilities.

## Use of artificial intelligence

OpenAI Codex assisted with improving of the manuscript language.

## Additional files

Additional file 1. Cohort counts (CSV). Each row represents one drug cohort, indexed in alphabetical order of the drug field in the saved sequence table. The four outcome columns from Same direction through Unavailable partition the baseline significant set. Final only counts tests outside that set that met the final threshold. Summing Same direction, Reversed and Final only recovers the final significant count.

Additional file 2. Verification script (Python). The script reads the saved sequence and fit-diagnostic tables of the worked example. It checks one-to-one correspondence of endpoint records, summarizes fit status and writes Additional file 1. It uses only the Python standard library. It does not fit models.

Additional file 3. Determinant matching by organism (CSV). For each of the six organisms, the distinct feature identifiers matched by the agnostic pattern set, their classification as acquired, chromosomal or other, and the identifiers counted by the organism preset. These are the data behind Table 2 and Fig. 2.

## Notes

### Competing Interest Statement

The authors have declared no competing interest.

## References

1. Earle SG, Wu CH, Charlesworth J, Stoesser N, Gordon NC, Walker TM, Spencer CCA, Iqbal Z, Clifton DA, Hopkins KL, Woodford N, Smith EG, Ismail N, Llewelyn MJ, Peto TE, Crook DW, McVean G, Walker AS, Wilson DJ. Identifying lineage effects when controlling for population structure improves power in bacterial association studies. Nat Microbiol. 2016;1(5):16041. doi:10.1038/nmicrobiol.2016.41.

2. Lees JA, Galardini M, Bentley SD, Weiser JN, Corander J. pyseer: a comprehensive tool for microbial pangenome-wide association studies. Bioinformatics. 2018;34(24):4310–4312. doi:10.1093/bioinformatics/bty539.

3. Masur PK, Scharkow M. specr: Conducting and Visualizing Specification Curve Analyses. R package. 2020. doi:10.32614/cran.package.specr.

4. Bates D, Mächler M, Bolker B, Walker S. Fitting linear mixed-effects models using lme4. J Stat Softw. 2015;67(1):1–48. doi:10.18637/jss.v067.i01.

5. Benjamini Y, Hochberg Y. Controlling the false discovery rate: a practical and powerful approach to multiple testing. J R Stat Soc Series B Stat Methodol. 1995;57(1):289–300. doi:10.1111/j.2517-6161.1995.tb02031.x.

6. Shapley LS. A value for n-person games. In: Kuhn HW, Tucker AW, editors. Contributions to the Theory of Games (AM-28), Volume II. Princeton: Princeton University Press; 1953. p. 307–318. doi:10.1515/9781400881970-018.

7. Firth D. Bias reduction of maximum likelihood estimates. Biometrika. 1993;80(1):27–38. doi:10.1093/biomet/80.1.27.

8. National Center for Biotechnology Information. Pathogen Detection Isolates Browser. Bethesda (MD): National Library of Medicine. https://www.ncbi.nlm.nih.gov/pathogens/isolates/. Accessed 23rd Sep 2026.

9. Schuster NA, Twisk JWR, ter Riet G, Heymans MW, Rijnhart JJM. Noncollapsibility and its role in quantifying confounding bias in logistic regression. BMC Med Res Methodol. 2021;21(1):136. doi:10.1186/s12874-021-01316-8.

